# Movement Preferentially Enhances Time Perception and Decision Making in ADHD

**DOI:** 10.64898/2026.12.11.773368

**Authors:** Tutku Öztel, Rose De Kock, Weiwei Zhou, J. Faye Dixon, Julie B. Schweitzer, Wilsaan M. Joiner, Martin Wiener

**Author notes:** Corresponding Author: Martin Wiener, Department of Psychology, George Mason University, 4400 University Drive, Fairfax, VA 22050.

## Abstract

Adults with attention deficit hyperactivity disorder (ADHD) exhibit differences in time perception compared to the general population. While existing results are heterogeneous regarding timing precision and accuracy, the differences and, in many cases, deficits, are a point of interest in understanding adult ADHD and making improvements to patients’ quality of life. Recently, we have found that allowing participants to freely move while estimating time intervals led to improvements in signal quality and improved decision-making, which could be explained via a Bayesian cue-combination framework. Here, we tested whether adults with ADHD would similarly benefit from movements or if, given differences in motor control, they would be unable to use their movements to improve performance. Participants made temporal judgments about the duration of auditory tones while manipulating a robotic handle in a “Free Movement” condition or being locked in place in a “Hold” condition. Our results found that, compared to controls, adults with ADHD exhibited a larger benefit from moving than control subjects, an effect partially driven by the fact that ADHD subjects exhibited worse performance when instructed to hold their dominant hand still on the robot arm and were more likely to elicit changes-of-mind in their decisions. Further, participants with ADHD exhibited a more optimal movement pattern during free movement, such that they committed more strongly to their decisions. Finally, by applying a drift-diffusion model of decision making to behavior, we found that this improvement in ADHD was exclusively due to an increase in both the drift rate and threshold of evidence accumulation, whereas controls exhibited an increase in non-decision time during Free Movement. Altogether, our findings suggest that ancillary movements can provide a scaffold by which adults with ADHD can better measure and perceive time intervals.

## Introduction

Attention Deficit Hyperactivity Disorder (ADHD) is a highly prevalent childhood onset neurodevelopmental condition, with significant symptoms persisting into adulthood for the majority (Sibley et al., 2016). Some of the most prominent symptoms of ADHD are inattention, hyperactivity, and impulsivity. Although adults are now the fastest-growing group receiving ADHD diagnoses (Staley, et al. 2023; London, et al. 2025), ADHD in adulthood remains significantly understudied. Advancing our understanding of the neurobiological and cognitive mechanisms that underlie adult ADHD could open pathways to develop precision-targeted, mechanism-based treatments (Zucker, et al. 2025). This need is urgent, as neither stimulant medications—the most commonly prescribed intervention—nor evidence-based behavioral therapies (e.g., Solanto et al., 2018; Adler, et al. 2020), neither of which were developed based on underlying mechanisms, consistently alleviate symptoms for all individuals (Barnard-Brak et al., 2020).

The symptoms of ADHD are commonly described as a disruption in attention, cognitive control, motor activity and emotional regulation, characterized by increased impulsivity. However, an additional and commonly reported symptom is a disruption in the sense of time (Faraone, et al. 2023). Indeed, “time blindness” is a common characteristic used to describe individuals with ADHD (Barkley, 1997). Over the past three decades, many studies have well-established a link between timing and ADHD, documenting differences in time perception in t both children and adults with ADHD (Metcalfe, et al. 2023; Mette, 2023). These differences in temporal processing are thought to underlie everyday challenges for people with ADHD, for example, from severely underestimating how long it will take to complete a project, arrive at appointments, or make it through a yellow traffic light before it turns red. ADHD individuals commonly overestimate intervals of time and are less precise in their measurement of temporal intervals. These timing related characteristics appear to exist independent of other disruptions in working memory or cognitive control (Metcalfe, et al. 2023), and correlate with the overall clinical picture of symptom severity (Fontes, et al. 2020; Taş Dölek, et al. 2021).

With regards to brain regions, numerous studies have compared activity in both children and adults with ADHD on timing tasks, with the general observation that ADHD individuals have less activity in the same regions associated with timing, such as the supplementary motor area, prefrontal and parietal cortices, and cerebellum (Hart, et al. 2012). Indeed, a recent “mega-analysis” of neuroimaging data for ADHD revealed that diagnosis and traits were associated with increased connectivity between the striatum and inferior frontal, insular, and supplementary motor regions (Norman, et al. 2024), all regions that are among the most active in time perception (Wiener, et al. 2010).

The study of time perception can take many approaches, such as testing different time scales, tasks, and sensory modalities. Additionally, studies in recent years have taken a novel approach to understanding time perception through the lens of movement (De Kock et al. 2021a). Timing can certainly be conceptualized as a perceptual process, but perceptual experiences are rarely passive and usually involve interactions with our environment. Principles such as active sensing and efference copy illustrate this idea; we often coordinate our movements to amplify or suppress sensory signals, and our brains utilize feedback connections between motor and sensory systems to predict the sensory consequences of our actions to optimize future movement strategies. Further, ADHD is associated with notable differences in motor characteristics, such as spatial and temporal variability of movement execution (Mostofsky et al. 2006), immature and impulsive responding (Dahan & Reiner, 2017; Mulder et al. 2010), task-irrelevant motor output (Mihali et al. 2018) and structural and functional brain differences in motor regions (Castellanos et al. 2002, Fassbender et al. 2011, Mostofsky et al. 2006). This intersection of motor and timing processes presents a novel avenue to study time perception in ADHD.

Recently, we have found a tight coupling between motor movements and perceptual time estimates. In this work, we found that, when subjects are allowed to freely move a robotic arm while judging the duration of auditory time intervals, their time estimates increase in precision (Wiener, et al. 2019). This effect appears consistently across tasks (Wiener, et al. 2019), modalities (De Kock, et al. 2023; Gladhill, et al. 2024), and difficulty of movement (De Kock, et al. 2021b). Further, we have found that by injecting a virtual “tremor” to the robotic arm, the precision effect is reduced as a function of tremor frequency (Gladhill, et al. 2024). By applying a drift-diffusion model of choice and decision-making (Ratcliff, 1978; Balci & Simen, 2014), we have further identified that the source of these improvements comes from improvements in both the threshold for responding, an index of improved decision-making, and the accumulation rate of evidence, an index of signal quality (De Kock, et al. 2021b; Gladhill, et al. 2024). These findings, combined with others in the literature demonstrating movement-timing enhancements, suggest the brain incorporates bodily movements as an adjunctive signal for the passage of time, which is combined with incoming sensory information in an optimal manner, consistent with Bayesian cue combination (De Kock, et al. 2021a).

These findings may have particular relevance for individuals with ADHD; indeed, ADHD participants commonly exhibit a host of motor systems, such as hyperexcitability (i.e. “fidgeting”), arousal dysregulation, and impulsivity (Kaiser, et al. 2015). A proposed reason for fidgeting, and the abundance of other ancillary motor movements in ADHD, is to compensate for a lower baseline level of activity in motor and premotor cortices (Geissler, et al. 2014). Under this framework, ancillary motor behaviors are not necessarily a symptom of under-activity, but a (unconscious) strategy to mitigate it. However, as we have found, motor movements can also have behavioral/cognitive benefits (see Hartanto et al., 2015; Sarver et al., 2015; Son et al., 2024) - it follows, then, that ancillary motor movements in ADHD may improve perception and decision making. Notably, this framework would also predict a larger improvement in ADHD than in Typically Developed (TD) controls; this comes from the fact that motor movements in normal cases can serve to distract and reduce performance. Indeed, we have shown that, when pushed to an extreme, motor movements shift from improving perception to hindering it (Gladhill, et al. 2024); further, we have also shown that noninvasive brain stimulation to premotor cortices leads to an improvement in sensorimotor timing in ADHD, whereas a deficit occurs in TD controls (Asad, et al. 2025). These findings suggest an inverted U-shape effect between movement and perceptual benefits, with ADHD and TD groups occupying different points along the curve. Consistent with this explanation, previous work has demonstrated that ancillary movements in ADHD, rather than pathological, provide a benefit to perception, cognitive control, and working memory (Schweitzer & Sulzer-Azaroff, 1995; Sarver et al., 2015; Hartanto, et al. 2016; Son et al., 2024; Hoy, et al. 2024).

In the present study, participants were tested on a temporal discrimination task in which they were instructed to move a robotic arm in some trials and prevented from doing so in others. We hypothesized that timing precision would overall be lower in the ADHD group than in the control group (Mostert et al. 2015). We also hypothesized that movement would improve timing precision as seen in our prior work (Wiener et al. 2019), and that this effect would be more pronounced in the ADHD group. We further predicted that these differences would be observable in task performance, motor parameters, and in drift-diffusion modeling of the behavioral task.

## Materials and Methods

### Recruitment and screening

We recruited participants from the University of California, Davis campus and Health System and surrounding community using fliers, social media posts, and a participant database from a previous ADHD study at the UC Davis MIND Institute (Son et al., 2024). All potential participants were pre-screened via Zoom or phone call. The eligibility criteria and the methods to confirm them are shown in Supplementary Table 1. In special cases, we made exceptions to particular criteria that we have noted in the table with our justification. In addition to the screening questionnaires, we collected demographic information. Screening questionnaires were evaluated by a licensed psychologist, clinician (JFD or JBS) to determine if eligibility requirements were met. All protocols in this study were approved by UC Davis’ Institutional Review Board and participants required to sign informed consent forms in order to participate and were paid $15/hour in gift card credit for their time spent on the screenings and experiment.

Our final participant pool included 20 controls (mean age = 20.4 ± 2.06) and 21 ADHD participants (mean age = 24.47 ± 6.9 sd). The gender breakdown included 19 women and 1 man in the control group, and 11 women, 5 men, and 5 non-binary or gender nonconforming individuals in the ADHD group. All participants with ADHD were either not taking stimulant medication, or medication-free of stimulants for 24 hours prior to testing. Participants prescribed non-stimulant medication for ADHD were excluded. Assessment of BAARS values revealed significantly higher values for the ADHD group on the BAARS Self-report total, Hyperactivity, Impulsivity, Inattention Symptom Count, and Impulsivity Hyperactivity Symptom Count (all p<0.001; values presented in Supplementary Table 2).

## Experiment

Participants were given an auditory temporal categorization - otherwise known as a “bisection” - task, during which they listened to 440 Hz tones ranging in duration from 1000-4000 ms (1000, 1260, 1580, 2000, 2520, 3170, and 4000 ms) and decided if they were “short” or “long” based on all tones heard so far (reference-free categorization). The task was performed using a robotic arm manipulandum (KINARM End-Point Lab, BKIN Technologies; Nguyen et al., 2019; Hosseini et al., 2017). This apparatus allowed participants to manipulate a cursor on a screen using a robotic arm that could move along a two-dimensional plane. Cursor coordinates and other movement parameters were recorded at 1000 Hz. Participants moved the cursor to a centralized target to begin each trial; once there, the arm was locked into place for 500ms, after which the choice targets were made visible for an additional 500ms. The trial structure and conditions are shown in Figure 1. In the “Hold” condition, the robotic arm remained locked for an additional 2000ms while the words “Get ready: Hold” appeared on the screen, after which the auditory tone was presented; the arm was then released after the tone duration elapsed in order for the participant to make their choice. In the “Free Movement” condition, the hold on the robotic arm was released, and the words ‘Get Ready: Move’ appeared on the screen. At this time, the participant could move freely both before and during the tone and then make their choice when it elapsed; if a response was made prematurely, the trial would be discarded and repeated. Choices were made by reaching to a “short” (left) or “long” (right) target, placed at 105° and 75° relative to the start location. Although this consistent mapping might be thought of as a confound that could affect choice behavior via motor or spatial biases, we verified in a previous study that the mapping had no significant effect on behavior by assigning half of our participants to a “short” = right and “long” = left mapping (Wiener, et al. 2019; De Kock et al. 2021b). Before testing, participants completed a short practice block for each condition to familiarize themselves with the task. There were 280 total test trials, and movement conditions were experienced in ten blocks of 28 trials each. The block order was pseudorandomized such that no condition was experienced for more than two blocks in a row.

**Figure 1.**
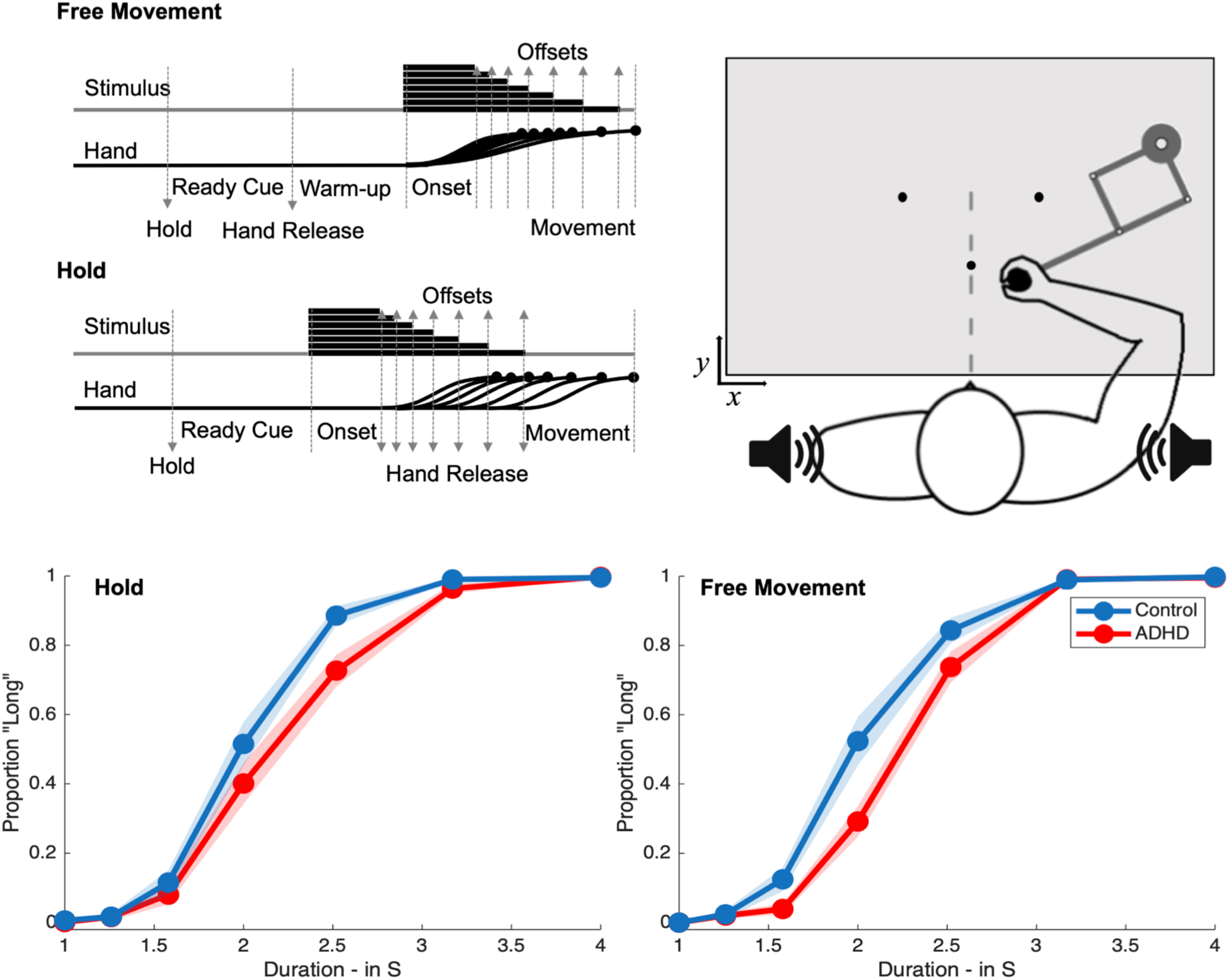
Task Design and Behavior. Top: participants performed a temporal categorization task (also referred to as a Bisection task), in which they were required to listen to tones of different lengths (1-4s) and categorize them into “short” and “long” duration categories. All participants were seated in front of a KINARM apparatus and held a handle on a robotic arm occluded from their view. To make a choice, participants had to move the cursor representing the arm position to one of two locations, counterbalanced between participants. In “Free Movement” blocks, participants were allowed to freely move the arm while the tone was playing, whereas in “Hold” blocks, the arm was restrained in place until the tone had elapsed. Bottom: average performance between ADHD and control subjects in Free Movement and Hold conditions. In both conditions, ADHD subjects were biased to categorize intervals as “short”. Shaded regions represent between-subject standard error.

### Analytical Approach

From each trial, we collected data about choice (“short” or “long”), reaction time (RT; time from tone offset to reaching the choice target), and movement distance (summed point-by-point Euclidean distance for each millisecond during the tone presentation). Trials were considered outliers and excluded if RT values were greater than three standard deviations away from a participant’s mean of their log-transformed RT distribution (Ratcliff, 1993). Using the choice data for each participant, we plotted the tone duration against the proportion of “long” responses (Plong) to produce a psychometric function fitted with a cumulative Gumbel distribution (this distribution is appropriate due to the intervals being log-spaced; Wiener et al., 2018; Wiener et al., 2019). One parameter of interest extracted from this distribution that indicates accuracy or bias is the bisection point (BP), the duration at which participants are equally likely to respond “short” or “long”, and for which higher values indicate interval underestimation and lower values indicate interval overestimation. The second parameter is the coefficient of variation (CV), calculated as half of the difference between the intersecting durations at 0.75 and 0.25 Plong divided by the BP, and is an index of precision for which lower values indicate higher precision and vice versa. We used the psignifit 4.0 software package in Matlab to estimate individual BPs and CVs (Schütt et al., 2016). For statistical analyses, we employed repeated measures ANOVAs to analyze BPs and CVs as a function of group and movement condition. We also used linear mixed models with subject as a random effects variable to analyze reaction times as a function of group and movement condition, and movement distance as a function of group and duration (movement trials only).

Additional movement parameters collected for this study included the “Short/Long Distance Ratio”, calculated as the ratio of the Euclidean distance from the position of the cursor in the Free Movement condition when the tone extinguished to both the short and long response locations; a value above “1” here indicates that the cursor is closer to the short target at duration offset, whereas a value below “1” indicates that the cursor is closer to the long target. We have previously demonstrated in this task that, as the interval elapses, subjects gradually move the cursor from nearby the “short” location to the “long” location (Wiener, et al. 2019). Also included was the “Force to Target”, calculated as the angle of maximum force exerted on the arm handle in the Hold condition when the tone extinguished; an angle above 90° indicates force was being exerted closer towards the “short” target while an angle below 90° indicates force was being exerted closer towards the “long” target. Similar to the Short/Long Distance Ratio, the Force to Target also exhibits a gradual shift from pointing closer to the “short” location to the “long” location as the duration elapses (Wiener, et al. 2019). We additionally calculated the average instantaneous velocity in the Free Movement condition, as well as the total area moved; the latter value was calculated by finding the area within the maximum boundaries of X and Y coordinates covered by subject movements via the Matlab functions boundary() and polyarea(). Finally, we measured the average force in Newtons exerted against the handle while subjects moved in the Free-Movement condition. For all movement measures, outliers were again assessed as those exceeding three standard deviations of the mean.

As a final measure, in the Hold condition, we calculated “Changes of Mind” (COM). That is, COMs represent trials in which the subject began initially reaching for one target, but then shifted towards a different target for their eventual choice (Resulaj, et al. 2009). COMs have been previously linked to evidence-accumulation models of decision-making, such that subjects continue to evaluate evidence before after the stimulus has extinguished (Stone, et al. 2022). For time estimation, we have previously demonstrated that COMs exist on the Hold version of this task; further, we have found that subjects tend to make appropriate transitions by shifting from “short” to “long” for long intervals, and “long” to “short” for short intervals, and also that COMs are not the reason for improvements in precision with Free-Movement (Wiener, et al. 2019). Nevertheless, we wanted to examine COMs in our sample to determine if ADHD participants were more prone to making them. To define COMs, we used the same method in our previous work, wherein we first calculated two vectors from the movement initiation location. The first (V1) was calculated as the vector from the movement initiation (when hand velocity exceeded 5 cm/s) to the location of max velocity. The second (V2) was calculated as the vector from the point of max velocity to the target location that subjects chose on that trial. These vectors were then used to calculate the angle θ as the angle between V1 and V2. If a subject continues from the start location to the same target, then V1 and V2 will proceed to the same point and θ will be small, but will be large if the subject changes to a different target. We used a criterion of θ > 30°, based on our previous report (Wiener, et al. 2019). We note that this method is similar to that used by Resulaj et al. (2009) to identify change-of-mind trajectories.

### Drift Diffusion Modeling

To better dissect our findings, we decomposed choice and RT data using a Drift Diffusion Model (DDM; Ratcliff, 1978; Wiecki et al., 2013; De Kock et al., 2021b; Gladhill, et al. 2024). Due to the low number of trials available per condition, we opted to use hierarchical DDM (HDDM) as employed by the HDDM package (version 0.9.8) for Python (https://github.com/hddm-devs/hddm). In this package, individual subjects are pooled into a single aggregate, which is used to derive fitted parameters by repetitive sampling from a hypothetical posterior distribution via Markov chain Monte Carlo (MCMC) sampling. From here, the mean overall parameters are used to constrain estimates of individual-subject estimates. HDDM has been demonstrated as effective as recovering parameters from experiments with a low number of trials (Wiecki et al., 2013).

We employed a method similar to our previous work (Wiener, et al. 2018; De Kock, et al. 2021b, Gladhill, et al. 2024), wherein we jointly modeled choice and RT using a “full” DDM, in which four parameters were set to vary: the threshold difference for evidence accumulation (a), the drift rate towards each boundary (v), the starting point, or bias toward a particular boundary (z), and the non-decision time (t_0_), accounting for remaining variance due to non-specific processes (e.g. perceptual, motor latencies). Our choice to include these four parameters was driven a priori by earlier modeling efforts for studies of timing and time perception (Tipples, 2015; Balcı and Simen, 2014; Wiener et al., 2018). Each parameter was separately evaluated for Free Movement and Hold conditions. Model construction was accomplished using the HDDMStimCoding class for HDDM, in which the starting point was split between both short and long response boundaries. Unlike the behavioral analysis, we included all trials here, and chose to model the probability of outliers using the p_outlier option, in which outliers were assumed to come from a uniform distribution at the right tail of the full RT distribution (Ratcliff and Tuerlinckx, 2002). This was done to avoid differential weighting of RTs from individual subjects in the full distribution; the probability was set to 0.05. Model sampling was conducted using 10,000 MCMC samples, with a burn-in of 1000 samples and a thinning (retention) of every 5th sample. Individual model fits were assessed by visual inspection of the chains and the MC_err statistic; all chains exhibited low autocorrelation levels and symmetrical traces. The resulting parameters were compared between groups and conditions. We note that a similar analysis was done previously by our laboratory in the evaluation of group differences of DDM parameters (Bader, et al. 2019).

## Results

### Psychometric results

We began analyzing the results by examining parameters from psychometric functions fit to individual subjects performance between conditions. A mixed-model ANOVA on the BP with condition (Free-Movement, Hold) and group (Control, ADHD) as within- and between-subjects factors, respectively, found no main effect of condition [*F*(1,39)=0.774, *p*=0.384] or interaction with group [*F*(1,39)=1.806, *p*=0.187], but did observe a significant main effect of group [*F*(1,39)=8.302, *p*=0.006 η^2^_p_=0.176], such that ADHD subjects were more likely to categorize intervals as “short” (Figure 2), thus shifting the psychometric functions to the right relative to Controls, regardless of the condition. We note that this likely reflects a true bias, as the average Control BP was 1.96s, close to the true geometric mean of the stimulus set (2s), the location commonly bisected in human subjects (Kopec, et al. 2010), whereas the average ADHD BP was 2.16s (Figure 2).

**Figure 2.**
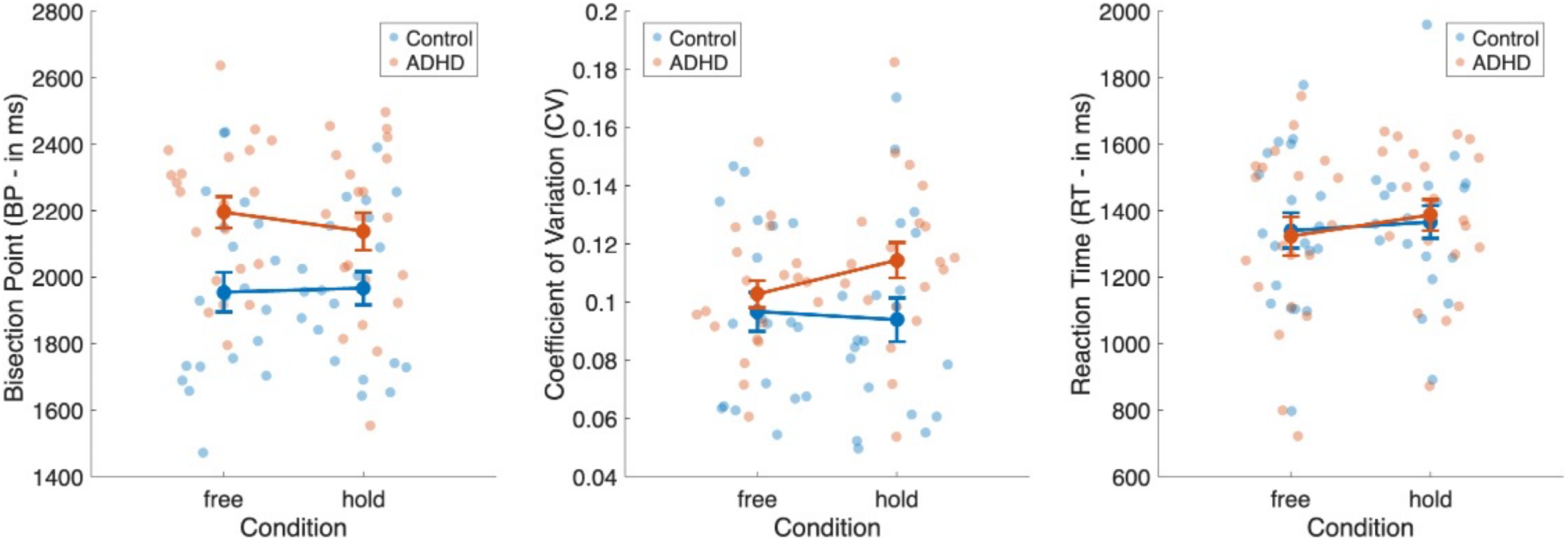
Changes in psychometric fit parameters. Left: the bisection point (BP), calculated as the duration on the psychometric curve subjects would equally classify as “short” or “long”, was significantly elevated in ADHD subjects compared to controls, regardless of condition. Middle: the coefficient of variation (CV), representing the normalized slope of the psychometric function, was significantly higher in the hold condition for ADHD than controls. Right: average reaction time (RT) for responding did not differ between groups or conditions.

A second mixed-model analysis on the CV with the same factors and levels also found no main effect of condition [*F*(1,39)=0.595, *p*=0.445] or interaction with group [*F*(1,39)=1.653, *p*=0.206], but a marginal main effect of group [*F*(1,39)=3.586, *p*=0.066]. To further disentangle the marginal effect, we conducted post-hoc independent-samples t-tests between groups for Free-Movement and Hold conditions, finding a significantly higher CV for ADHD subjects than Controls only in the Hold condition [*t*(39)=2.143, *p*=0.038, Cohen’s *D=*0.67] and not in the Free-Movement condition [*t*(39)=0.983, *p*=0.332] (Figure 2).

For RT, a similar analysis to that conducted for the BP and CV found no effect or marginal effect (all *p*>0.05). However, a Linear Mixed Effects model with duration, condition, and group as covariates demonstrated an overall effect of duration regardless of experimental condition and group on RTs (ß = −0.063, SE = 0.00338, 95% CI = [-0.0696 −0.05639], p < 0.001), with faster RTs for longer durations. Similarly, there was an overall effect of experimental condition on RTs (Mhold - free movement =-0.5754, SE = 0.01647, 95% CI = [-0.6077 −0.54315], p < 0.001), where RTs were faster for Free-Movement, compared to Hold condition. The slope difference between groups demonstrated that the slope that depicts the linear relationship between duration and RT was significantly steeper in the negative direction for individuals with ADHD, compared to Controls (ßDuration * ADHD - Control = −0.0159, SE = 0.00676, 95% CI = [-0.0291 −0.00261], p = 0.019), indicating that duration was a stronger predictor of RT for individuals with ADHD, compared to healthy controls. Similarly, there was a significant slope difference between experimental conditions, revealing a steeper slope for free movement, compared to hold condition (ßDuration * hold - free movement = 0.0953, SE = 0.00676, 95% CI = [0.082 0.10852], p < 0.001). This result indicates that duration predicted RTs stronger for free movement, compared to the Hold condition. Finally, the slope difference across groups were significantly larger compared to the slope difference between experimental conditions (ßDuration * ADHD - Control * hold - free = 0.0511, SE = 0.01352, 95% CI = [0.0246 0.07765], p < 0.001). This result indicates that the slope difference between individuals with ADHD and healthy controls was more pronounced compared to the overall slope difference across experimental conditions (Supplementary Figure 1).

### Change in Motor/Decision Parameters

For the Short/Long Distance Ratio, a mixed-model ANOVA with duration and group as within- and between-subjects factors^1^, respectively, found a main effect of duration [F(2.437,90.154)=8.302, p<0.001 η^2^_p_=0.361], such that subjects followed the strategy observed in our previous work (Wiener, et al. 2019; De Kock, et al. 2021b) by having the arm closer to the “short” target location at the offset of the shortest duration and gradually moving it towards the “long” target location as the duration elapsed. A marginal interaction with group was also observed [F(1,39)=2.829, p=0.054 η^2^_p_=0.071], and no main effect of group [F(1,37)=1.222, p=0.276]. To further understand the marginal effect, we calculated the slope of the distance ratios as a function of duration and compared them directly, finding that the slope was significantly steeper in the ADHD group than Controls [Mann Whitney U = 266, *p*=0.033, rank biserial correlation = −0.4], such that they were closer to the “short” target than controls for short intervals, and closer to the “long” target than controls for long intervals (Figure 3).

**Figure 3.**
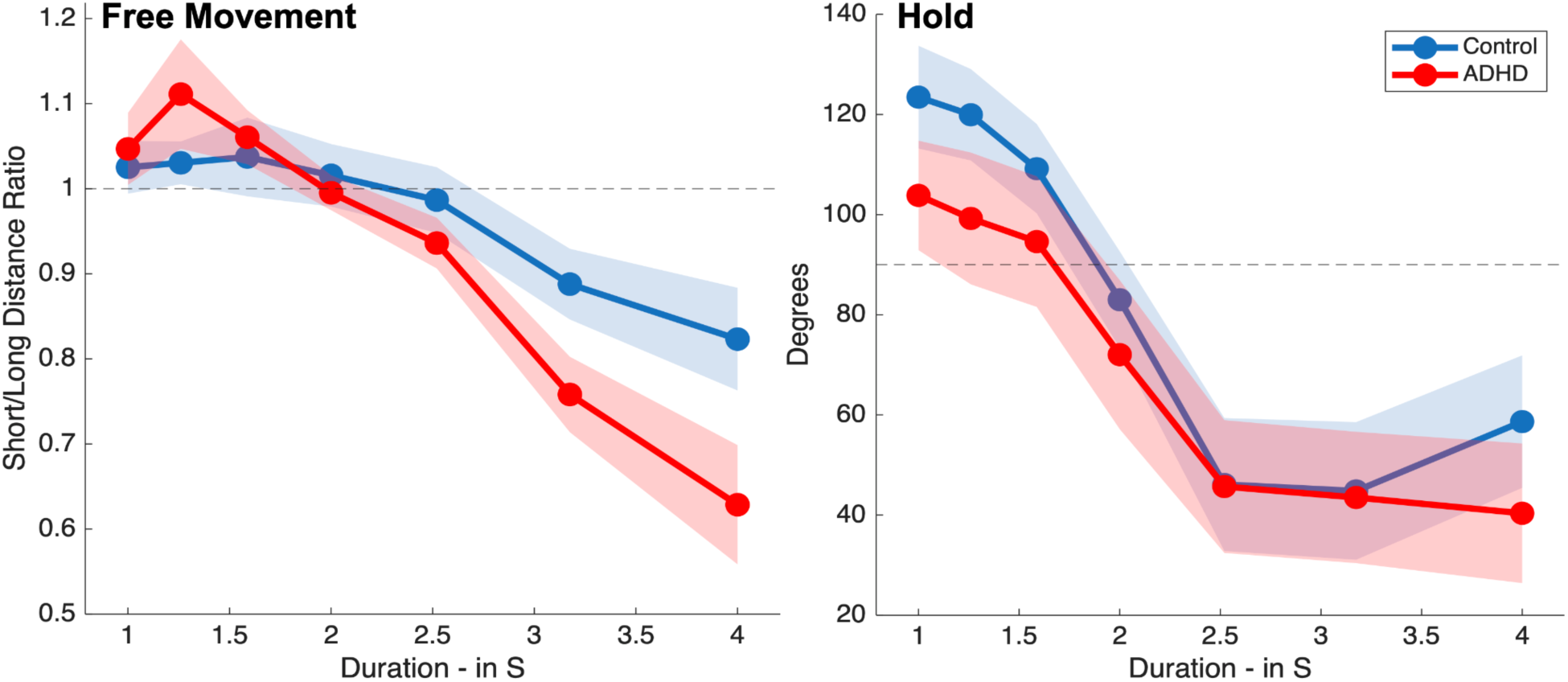
Choice-related movement parameters. Left: average ratio between the distance from the hand to the short and long duration choice targets as a function of presented duration in the Free-Movement condition; values above 1 indicate the hand was closer to the “short” target at duration offset and below 1 indicate it was closer to the “long” target. Right: average direction, in degrees, of maximum force exerted against the handle in the Hold condition as a function of presented duration; values above 90 indicate the subject was pushing the handle in the direction of the “short” target at duration offset and below 90 indicate it was closer to the “long” target. Both groups exhibited an optimal strategy by gradually moving closer or exerting force in the direction of the “long” target as the interval elapsed, yet ADHD subjects exhibited this strategy significantly more than control subjects in the Free-Movement condition; no significant difference was observed in the Hold condition. Shaded regions indicate between-subject standard error.

For the Force to Target data, a similar analysis to the above found a main effect of duration [F(2.622,102.267)=41.058, p<0.001 η^2^_p_=0.513], again replicating our previous findings, wherein subjects were exerting maximum force in the direction of the “short” target at the offset of shorter intervals and gradually towards the direction of the “long” target as the interval elapsed. However, no interaction with group [F(2.622,102.267)=0.757, p=0.504] or main effect of group [F(1,39)=0.694, p=0.41] was observed (Figure 3).

### Movement Length as a function of duration

Linear mixed effects model revealed only a significant main effect of duration on movement length (ß = 0.003, SE - 9.64e-5, 95% CI = [0.0011 0.0049], p = 0.002). On the other hand, the main effect of group, as well as the interaction between duration and group on movement length were not statistically significant (p = 0.948 and p = 0.725, respectively).

### Force magnitude as a function of duration

Linear mixed effects model revealed a positive relation between duration and force magnitude (ß = 0.0257, SE = 0.0028, 95% CI = [0.0202 0.03124], p < 0.001. Furthermore, duration was a stronger predictor of force magnitude for individuals with ADHD, compared to healthy controls (ßcontrol - ADHD = −0.0139, SE = 0.0056, 95% CI = [-0.0250 - 0.00292], p = 0.013). On the other hand, the average force magnitude, regardless of the duration, was comparable across groups (p = 0.334).

### Velocity and area as a function of duration

For an easier interpretation of the regression coefficients, we applied linear scaling on velocity, where we multiplied velocity with 10000. After this scaling, we filtered out all trials with scaled velocity smaller than −200. Note that this scaling method does not result in any change in p values. Linear mixed effects model revealed an overall increase in response velocity for longer durations (ß = 17.0, SE = 2.38, 95% CI = [12.32 21.682], p < 0.001). Furthermore, individuals with ADHD showed greater velocity compared to healthy controls (Mcontrol - ADHD = −24.5, SE = 10.67, 95% CI = [-45.56 −3.527], p = 0.028). Similarly, stimulus duration was a stronger predictor of response velocity for individuals with ADHD, compared to healthy controls (ßduration*control - ADHD = −10.1, SE = 4.75, 95% CI = [-19.51 −0.784], p = 0.034). These results were not observed for area (all p > 0.05).

### Median split of performance by movement length

For psychometric performance on the main task, in order to better understand the impact of movement on timing performance, we conducted a median-split analysis on performance as a function of movement length. We have previously shown that this analysis can reveal differences in perceptual performance between trials on which subjects moved more versus less (De Kock, et al. 2021b). To do this, we calculated the median normalized movement length for each subject, by dividing the movement length on each trial by the duration presented - the normalization procedure was done to overcome the limitation that longer durations were characterized by longer movement lengths in general. After, we re-fit psychometric functions to the data for each subject/condition between “high movement” trials and “low movement” trials, defined as those above and below the median movement length for each subject, respectively. A repeated-measures ANOVA with movement and group was within- and between-subjects factors, respectively, on the BP found no effect of movement [F(1,39)=1.593, p=0.214] or interaction with group [F(1,39)=0.237, p=0.629], but a main effect of group [F(1,39)=9.152, p=0.004, η^2^_p_=0.19], reflecting the shift in the BP between ADHD and Control groups and indicating that this effect did not depend on how much the subject moved in either group. However, for the CV, a main effect of movement was observed [F(1,39)=4.616, p=0.038, η^2^_p_=0.106], such that the CV was higher on low movement trials compared to high movement, and a marginal interaction with group [F(1,39)=4, p=0.053, η^2^_p_=0.093] with no main effect of group [F(1,39)=1.204, p=0.279]. Post-hoc tests revealed this marginal difference was due to only the ADHD group exhibiting a difference between high and low movement [*t*(39)=-2.97, *p*_bonferroni_=0.005, Cohen’s *D* = 0.858] and not Controls [t(39)=-0.104, p_bonferroni_=0.918] (Figure 4).

**Figure 4.**
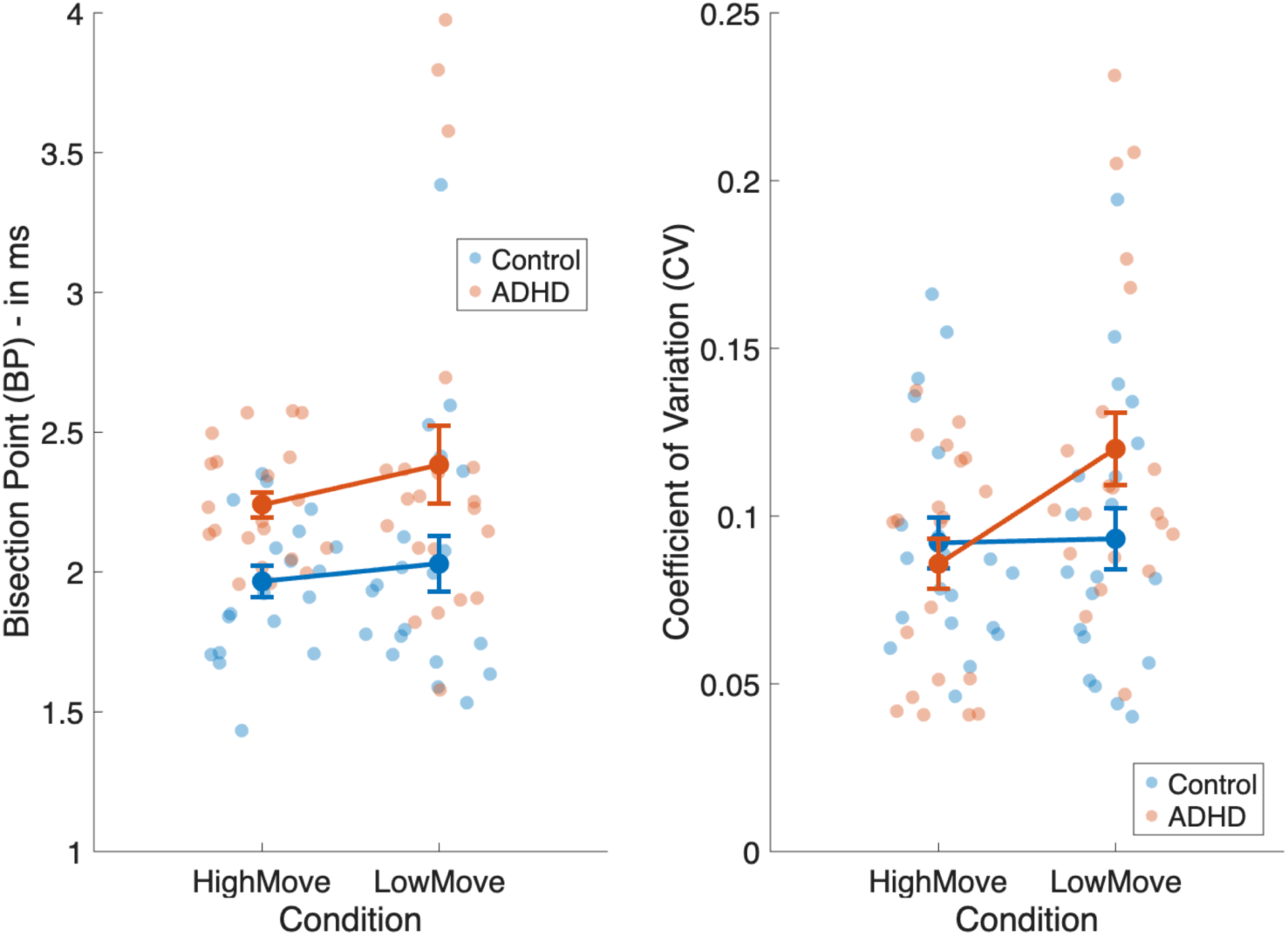
Behavioral performance split by movement length. Performance on the Free Movement blocks was split per subject based on the normalized movement length across trials into “High” and “Low” movement conditions. For the bisection point (left), no difference was observed between movement conditions for either group. For the CV (right), ADHD subjects exhibited a significantly larger increase in precision with movement than control subjects.

### Changes of Mind

We initially observed that COMs were present in our data for both groups, yet only on a minority of trials (mean = 9.8% ± 7.5)^2^. To compare the number of COMs between groups, we log-transformed the values for each subject, finding that ADHD subjects produced more COMs than in Controls [Mann-Whitney U = 273, *p=*0.048, rank biserial correlation = −0.368]. To further understand this effect, we split COMs trials into so-called “corrective” and “spoilt” responses (Stone, et al. 2022). Here, a “corrective” response is one in which the subject changed from initially pointing in the incorrect choice direction to the correct choice, with “spoilt” responses being the opposite. Because we included seven intervals in our set, with the middle interval located at the geometric mean, we excluded this duration from our splitting process, finding significantly more “spoilt” COMs for ADHD subjects than Controls [U = 278.5, *p*=0.029, rank biserial correlation = −0.396], but only a marginal difference in “corrective” COMs [U = 66.5, p=0.071], with spoilt responses occurring on a smaller minority of trial for both groups than regular COMs (mean = 2.2% ± 1.8).

To determine if the presence of COMs influenced our findings, we removed all COM trials from both data-sets and re-fit psychometric curves to data from the Hold condition, then repeated our mixed-model ANOVAs on the BP and CV between Free-Movement and Hold conditions. For the BP, the same effects remained, with no effect of movement or interaction with group (both *p*>0.05), but a main effect of group with the BP again significantly higher for ADHD [*F*(1,38)=9.174, *p*=0.004,η^2^_p_=0.194]. For the CV, we again found the same main effects and interactions, with no main effect of movement or interaction with group (both *p*>0.05), but a main effect of group [F(1,38)=4.462, p=0.041,η^2^_p_=0.105] with a specific difference between ADHD and Controls on the Hold condition [*t*(38)=2.466, *p_bonferroni_=0.018, D=*0.817]. Crucially, removing COMs reduced the CV for both groups, such that the CV was now lowest for Controls in the Hold condition and ADHD subjects were equivalent on Free-Movement and Hold conditions (Supplementary Figure 2). One possibility, then, is that relative improvement on Free-Movement was due to poor performance on the Hold condition in ADHD induced by decision uncertainty. To explore this further, we conducted a final “best of the best” analysis, in which we compared performance on the Hold task without COMs against performance on Free-Movement trials in which movement was above the median rate, from our split-half analysis reported above. Here, no main effects of movement or group were observed (both *p*>0.05), but an interaction between the two was instead found [F(1,39)=7.281, p=0.01,η^2^_p_=0.157], such that the CV was lower on Free-Movement compared to Hold for ADHD subjects[*t*(39)=-2.632, *p_bonferroni_=*0.012, *D*=0.667], but not Controls [*t*(39)=1.201, *p_bonferroni_*=0.237]. Thus, even with COM trials removed, movement led to better performance in ADHD.

### Change in DDM parameters

We investigated whether the effect of experimental condition on each DDM parameters depended on between group effects with separate 2 (experimental condition as repeated factor: free movement or hold) x 2 (group as between factor: ADHD or Control) Mixed Design Analyses of Variance (ANOVA) (Figure 5).

**Figure 5.**
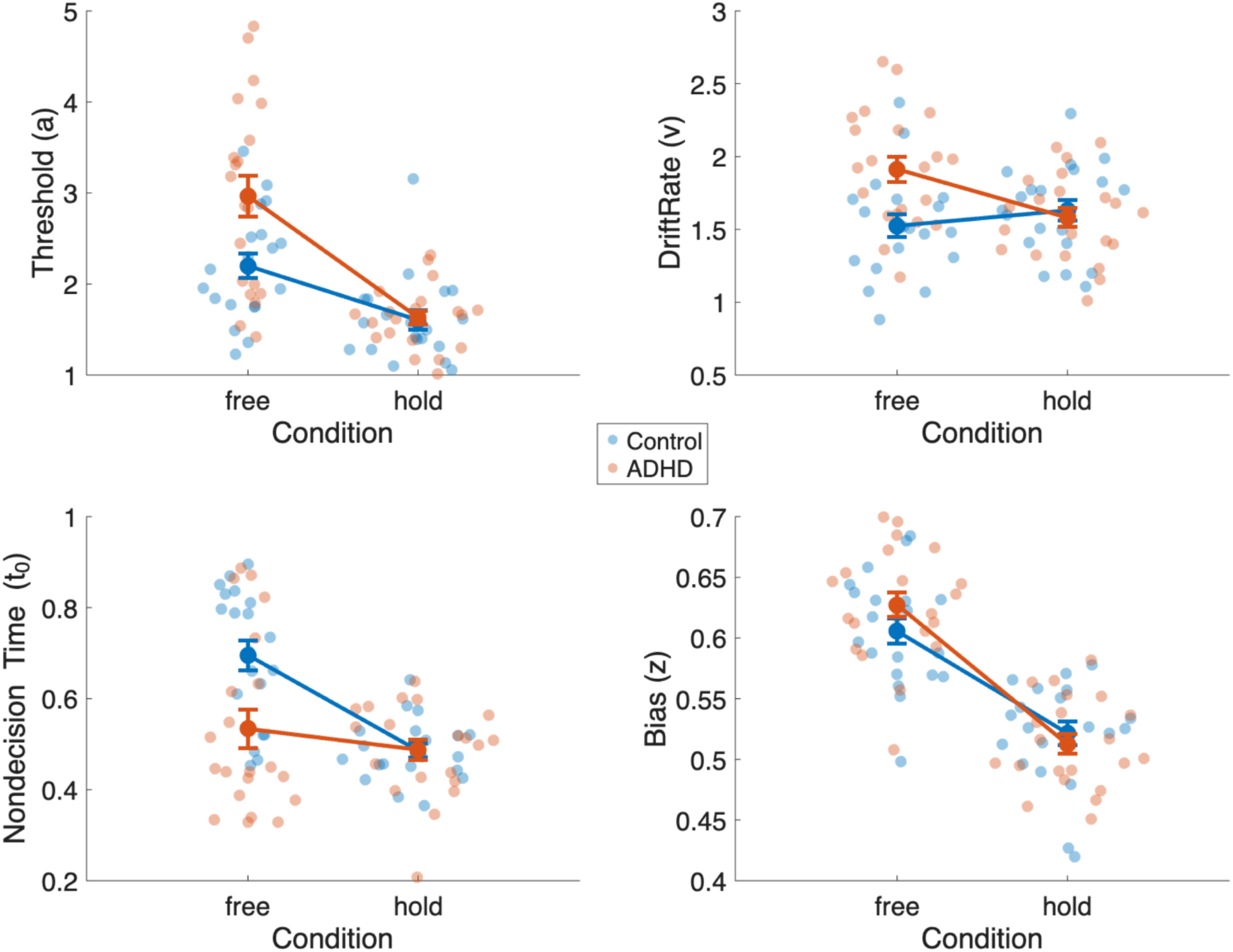
Drift diffusion model parameters. Upper left: the threshold parameter (a) exhibited both a significantly higher value for ADHD subjects than control subjects in the hold condition, as well as a significantly larger difference between Hold and Free-Movement. Upper right: a similar effect was observed for the drift rate (v), where no difference between Hold and Free Movement was found for control subjects. Lower left: for nondecision Time (t_0_), controls had significantly longer times in the Free Movement condition compared to ADHD subjects. Lower right: for bias (z), no difference was observed between groups, while a significantly higher bias was observed in the Free-Movement condition.

### 1- Threshold

Mixed design ANOVA revealed a significant interaction between experimental condition and group on decision threshold F(1,39) = 9.9, p = 0.003, η^2^_p_ = 0.203). Post hoc comparisons revealed that individuals with ADHD demonstrated a significantly higher decision threshold in free movement condition compared to healthy controls. (t(39) = 2.887, p_bonferroni_ = 0.038; Mfree movement ADHD = 2.96, SE = 0.1852; Mfree movement control = 2.20, SE = 0.1898). This result indicates that overall, individuals with ADHD demonstrated more cautious responses in free movement condition compared to healthy controls. Similarly, individuals with ADHD showed a higher decision threshold in free movement condition compared to hold condition ( t(39) = 8.135, p_bonferroni_ < 0.001; Mhold ADHD = 1.63, SE = 0.0889). All remaining comparisons were either nonsignificant or did not yield theoretically meaningful comparisons.

### 2- Drift rate

There was a significant interaction between the experimental condition and group on drift rate (F(1,39) = 15.91, p < 0.001, η^2^_p_ = 0.29). Post hoc comparisons further revealed that compared to healthy controls, individuals with ADHD demonstrated higher drift rate in free movement condition (t(39) = 3.33, p_bonferroni_ = 0.011; M free-movement ADHD = 1.91, SE = 0.0816; M free-movement control = 1.52, SE = 0.0836). Furthermore, individuals with ADHD demonstrated higher drift rates in free-movement compared to the hold condition (free ADHD - hold ADHD = t(39) = 4.33, p_bonferroni_ < 0.001, M hold ADHD = 1.58, SE = 0.0674). All remaining pairwise comparisons were statistically not significant (all p_bonferroni_ > 0.05). These results suggest that integration of decision input benefits from the Free-Movement condition, particularly for individuals with ADHD.

### 3- Nondecision time

Mixed design ANOVA revealed a significant interaction between the experimental condition and group on nondecision time (F(1,39) = 8.69, p = 0.005, η^2^_p_ = 0.182). Post hoc comparisons revealed lower nondecision time for individuals with ADHD compared to healthy controls during free movement condition (t(39) = −3.003, p_bonferroni_ = 0.028, Mfree movement ADHD = 0.534, SE = 0.0376; Mfree movement control = 0.696, SE = 0.0385). Furthermore, for healthy controls, nondecision time was significantly longer in free movement compared to hold condition (t(39) = 5.2744, p_bonferroni_ < 0.001; M hold control = 0.486, SE = 0.0194). All remaining comparisons either could not reach statistical significance or provide substantial theoretical insight.

### 4- Bias/start point

The interaction between experimental condition and group on decision bias (i.e., start point) was statistically significant (F(1,39) = 4.2, p = 0.047, η^2^_p_ = 0.097). For individuals with ADHD, post hoc comparisons revealed larger bias towards long responses in free movement compared to hold condition (t(39) = 10.903, p_bonferroni_ < 0.001; M free-movement ADHD = 0.627, SE = 0.01018; M hold ADHD = 0.512, SE = 0.00873), which also applied to healthy control (free control - hold control = t(39) = 7.776, p_bonferroni_ < 0.001, M free-movement control = 0.606, SE = 0.01043; M hold control = 0.522, SE = 0.00895). All remaining comparisons were either nonsignificant or theoretically meaningless.

## Discussion

The results of our experiments demonstrated that movement provides an adjunctive benefit to adults with ADHD when estimating time intervals and making decisions based on their duration. Specifically, when examining performance on an auditory temporal categorization task, we found that adults with ADHD had poorer precision when judging interval duration; yet, when allowed to move the robot arm freely while judging the auditory duration, this deficit was ameliorated, such that ADHD adults exhibited equal or better performance than Control group subjects. This effect was further demonstrated in movement patterns exhibited by ADHD subjects when freely moving, and also exhibited when dividing trials into those on which subjects moved more or less. Finally, by applying a drift-diffusion model of choice and behavior, we were able to tie these improvements to specific parameters associated with evidence accumulation and decision-making. Altogether, our findings support the theory that movement, rather than being a distraction, can provide a supportive effect in ADHD for time perception.

For movement, both ADHD and Control subjects exhibited distinct motor patterns. Crucially, no instructions were given in these tasks regarding *how* subjects should move, but simply that they were encouraged *to* move. As a result, movement patterns were idiosyncratic across subjects; yet, both groups converged on a similar strategy. Because the task is set such that subjects must classify an interval as “short” or “long” at two distinct locations, the optimal strategy in this task is to be closer to the “short” target in the beginning of the trial and gradually move closer to the “long” target as the interval elapses, a strategy exhibited by both humans and animals on this task (Wiener, et al. 2019; Gouvea, et al. 2014; Machado & Keen, 2003). In the Hold version of the task, where subjects cannot move the arm until after the tone has elapsed, the optimal strategy is to instead exert force on the arm in the direction of the “short” target and then gradually shift that force to the direction of the “long” target, in preparation for a ballistic movement. Notably, while both groups exhibited these strategies, they differed between conditions, wherein ADHD subjects were statistically indistinguishable from Controls on the Hold version, but employed the optimal strategy significantly more on the Free-Movement version. That is, ADHD subjects were closer to the “short” and “long” targets than Controls were for shorter and longer intervals, respectively. This difference suggests that, when ADHD subjects are actively engaged in moving, they are preferentially able to process the interval such that their motor systems are actively engaged in the timing and decision-making process. This finding is noteworthy, as ADHD subjects were not found to reliably move for longer distances, more vigorously, or in larger areas than Controls, except for a tendency to increase in speed as the interval elapsed. Further support for this comes from our median-split analysis of Free-movement trials, where we found that trials on which ADHD subjects engaged in relatively greater movement lengths were associated with improved performance.

However, the above finding presents an unusual discrepancy; despite engaging in the optimal strategy more than Controls, ADHD subjects were consistently biased to respond “short” across both Free-Movement and Hold conditions. Initially, one possibility is that ADHD subjects have an inherently slower perception of time, such that equivalent intervals appear to last for briefer amounts of time compared to Control subjects. Indeed, a large body of work suggests that ADHD may be characterized by a slower internal clock, such that individuals with ADHD are unable to accurately track the passage of time and thus experience time as “flying by”. A similar account is provided by attentional models, which suggest that subjects with ADHD are unable to maintain their attention to time, and thus encode shorter durations. Appeals to the neurotransmitter dopamine are also accordant, with ADHD individuals suggested to have lower dopamine availability connected to dopamine’s well-known links to the speed of the internal clock, such that higher dopamine levels are associated with faster internal clock speeds. Yet, none of these accounts can account for the movement data described above. Indeed, for the middle interval of the stimulus set (2s), ADHD subjects were equidistant between the “short” and “long” target locations (Figure 3), and thus should have been equally-split between choosing these alternatives, as Control subjects were; instead, they chose “short” significantly more often. An alternative possibility, then, is that their internal clock speed was actually comparable to Controls, if not better, yet their decision-making was biased to respond “short”, either due to a lower confidence in their responses driven by uncertainty (Kopec & Brody, 2010), or a difference in their prior distribution of intervals; that is, ADHD subjects estimate time correctly, but remember them as being shorter (Lieving, et al. 2006). We note, in either case, that all subjects here were tested off medication. As dopaminergic agonists (e.g. methylphenidate) have been shown to normalize ADHD time estimation biases (Rubia, et al. 2009), the addition of medication here may also bring into alignment psychometric functions with movement patterns.

While the results described above suggest ADHD subjects benefitted from movement, there is also evidence that not moving, for them, incurred a cost. On Hold trials, ADHD subjects exhibited significantly lower precision in their responses, as measured by the CV, compared to Controls. Further, when splitting responses on Free-Movement trials by how much each subject moved, we observed significantly greater precision with more movement exclusively for ADHD subjects. These findings suggest that while movement can provide an ancillary benefit for temporal perception and decision making in ADHD, restricting movement impairs performance. Corroborating this, we also found that ADHD subjects were more likely to engage in so-called “changes-of-mind” on Hold trials than Controls. Changes of mind have been found observed previously in decision-making tasks, with the dominant theory being that they reflect post-decisional weighing of evidence. That is, subjects may initially commit to a decision, but continue to weigh the evidence until a change-of-mind boundary has been crossed; thus, an initial impression of these data is that ADHD subjects may have a lower boundary for changing their minds.

However, these models assume that changes-of-mind, when they occur, are corrective by switching to the appropriate response, and indeed most of them were; however, a minority of changes-of-mind are “spoilt” responses, in which the subject shifts from the correct response to the incorrect one (Stone, et al. 2022). Here, we found that ADHD subjects also engage in more spoilt responses than Controls, but not necessarily corrective ones. Crucially, by removing changes-of-mind from our data, precision improved in ADHD to a level comparable with Free-movement. Yet, moving still provided a benefit, as restricting our analysis on Free-movement trials to those on which movement was high still found this level of precision enhanced relative to Hold trials without changes-of-mind. Thus, these findings suggest that movement provides a benefit in ADHD, yet that restricting movement produces an impairment.

By applying a drift-diffusion model framework to our results, we were able to find additional evidence and nuance supporting the above position of preferential enhancement with movement in ADHD. The drift-diffusion model decomposes choice and reaction time measurements into distinct components of the decision process. The general framework of the model thus assumes that subjects accumulate noisy evidence for a decision towards one of two boundaries - in this case deciding whether to categorize the interval as long or short. Here, we found that the drift rate of evidence, a marker of signal-to-noise ratio (Voss, et al. 2004), was higher in ADHD subjects than controls on the Free-Movement condition, but equivalent between groups on the Hold condition, such that moving led to a faster drift rate in ADHD. We have previously found that changes in drift rate can explain differences in precision, such that higher drift rates lead to reductions in the CV (Gladhill, et al. 2024). This finding also matches an earlier drift-diffusion model analysis of time perception performance in children with ADHD (Shapiro & Huang-Pollock, 2019) in which ADHD children were characterized by a *slower* drift rate than TD Controls; notably, in the Shapiro & Huan-Pollock (2019) study, movement was likely restricted, and so the lower rate there may have come from a higher cost incurred in children for not moving. Notably, this study also observed that the bias parameter, reflecting tendency to make one response choice over another, was closer to the “short” boundary in ADHD. We observed a similar shift in bias here, but only between Free-Movement and Hold conditions and not between groups, and so between-group differences cannot be ascribed to differences in this parameter. Further, as the present study was conducted in adults, the difference between our findings and theirs may be due to effects of maturation.

We also observed a lower threshold between the boundaries in the Hold version compared to Free-Movement in both ADHD and Controls, yet with a higher threshold in ADHD on Free-Movement trials. The threshold here represents the amount of evidence needed to commit to a decision, and can reflect decision uncertainty. A higher threshold on Free-Movement may have resulted from subjects believing that movement afforded them greater flexibility before committing to a choice. The finding that ADHD subjects had an even higher threshold thus suggests that these subjects particularly benefited from this flexibility, and matches the movement patterns observed by these subjects. We have also shown that changes in the threshold can predict differences in precision (Gladhill, et al. 2024), yet are not as strong a predictor of performance.

Finally, an unexpected finding was that the non-decision time was elevated in Control subjects on Free-Movement compared to both the Hold condition and ADHD subjects, who were equivalent between conditions. The non-decision time parameter is less well-understood, as it typically is used to capture variances *not* associated with the drift-diffusion decision process. Thus, non-decision time can reflect a combination of motor latencies in making a response and processing delays in initiating the drift process. Here, the observation of a higher non-decision time for Controls, but not ADHD subjects, on the Free-Movement version of the task suggests that these subjects in fact found Free-Movement more difficult. Indeed, previous work has shown that non-decision times are elevated when task-switching between conditions (Schmitz & Krämer, 2023), and that attentional engagement predicts variability in non-decision times (Nunez, et al. 2017). As such, if Control subjects found the requirement of movement to be a distraction, thus requiring greater focus to compensate, this would elevate non-decision times.

In our previous investigations of movement and time perception, we outlined two possible mechanisms by which movement could lead to improvements (De Kock, et al. 2021a). The first, called Active Sensing, suggests that ancillary movements lead to an enhancement and sharpening of population responses within sensory cortices, such that timing is enhanced at the level of sensory representation. The second, called Feedforward Enhancement, suggests that sensory signals conveying temporal information are combined with efferent motor signals in premotor regions, such as the supplementary motor area (SMA). At the behavioral level, either mechanism should manifest as an optimal combination of sensorimotor cues, following Bayesian cue-combination models, in which the combined percept is driven by the combined variances of each signal. While our results do not have neural data to fully support either framework, we suggest they are more supportive of the Feedforward Enhancement account than Active Sensing, as the latter account would predict that auditory enhancement would also have reduced the bias to respond “short” in ADHD subjects. Further, the Feedforward Enhancement mechanism could explain why ADHD subjects engaged in a more optimal movement strategy, as motor signals would have provided an unbiased estimate of time. For cue-combination, previous work from our group has shown that, while subjects should combine sensorimotor signals optimally, there are wide individual differences in how well subjects do this (De Kock, et al. 2023). One factor, not considered in that work, is the attentional capacity of the subject, as assessed here.

The Feedforward Enhancement effect and cue-combination framework can also explain why Control subjects may have shown little benefit from movement, as well as why performance suffered on the Hold version for ADHD subjects. Under these frameworks, if the motor signal instead provides more noise, either through the effort required to *suppress* movement in ADHD, or through the effort required to *ignore* movement in Controls, then the Feedforward signal should instead interfere, and the combined estimate become noisier and less reliable. Together, these findings match an inverted-U model of movement and cognitive performance in both ADHD and Controls (Figure 6), wherein ADHD subjects initially lie at a lower level than Controls with low movement, but are brought to a higher point when movement is added. In contrast, movement *can* enhance performance in Controls, but only by a smaller margin and with smaller increases; too much thus leads to falling on the other side of the curve and impairment. We note that a similar model can also explain the effects of noninvasive brain stimulation of prefrontal cortices in ADHD, where a similar difference between groups has been observed (Asad, et al. 2025).

**Figure 6.**
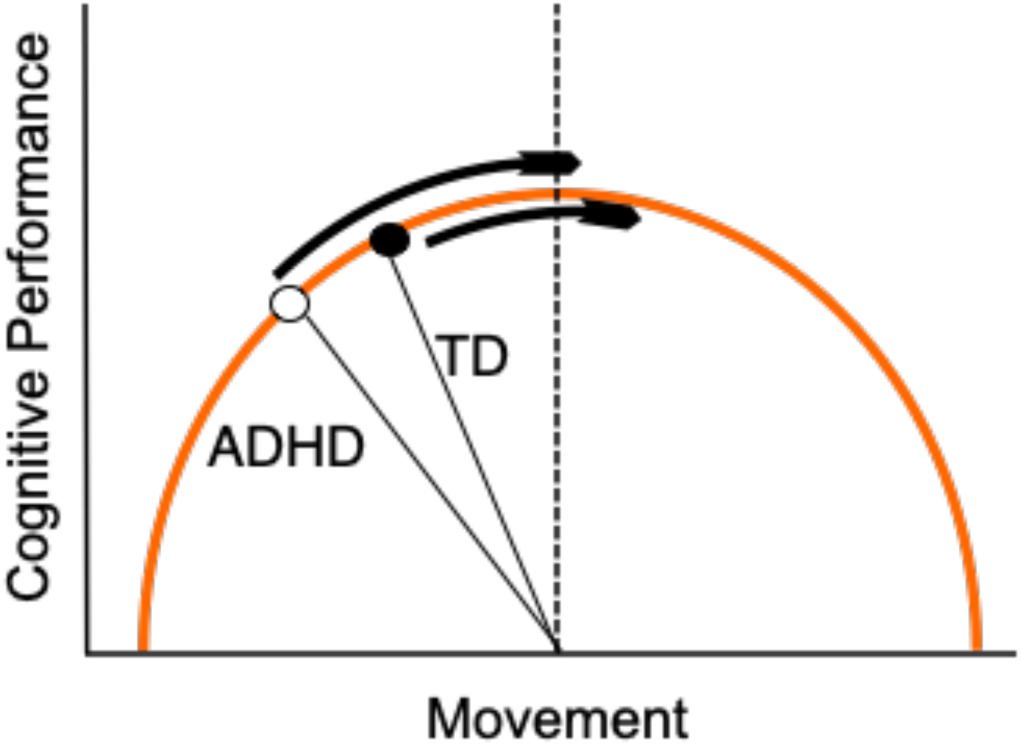
Hypothetical relationship between the effect of movement on cognitive performance, depending on initial state, following an inverted-U-shaped distribution. ADHD subjects benefit from noise due to a lower starting point, thus leading to improved performance, whereas TD subjects experience a smaller increase in performance. We further note that the lower starting point for ADHD subjects also explains why restricting movement leads to impaired performance.

While the findings described above provide insight to ADHD, movement, and timing, there are notable limitations. The first is that the sample size is modest, and so translation of these findings to the larger population is unknown, yet this size was necessary due to the rigorous and deep evaluation of patients by the clinical team for inclusion. The second is that, owing to the evaluation process, there was an unbalanced composition of gender and sex between experimental groups, which precluded analyses of these variables. However, we note that sex effects in time perception are typically small, inconsistent, with females generally demonstrating a minor underestimation of time intervals relative to males (Hancock & Rausch, 2010), which would be opposite to the pattern observed in our study. We believe these limitations are further tempered by the opportunity here to present on an understudied population, adults with ADHD, on a task design with a wealth of findings.

Altogether, our findings suggest that movement both helps and hinders perceptual performance and decision-making in ADHD. These findings provide an important lens for understanding and interpreting cognitive effects, as many studies either restrict movement, or do not account for it. Further, these findings suggest that movement plays a particular role in ADHD subjects that can be used to alleviate attentional issues. Exploring this with additional work could thus provide avenues for alternative or adjunctive therapies and interventions in the classroom, work environments, or other aspects of daily life.

## Footnotes

1 Two subjects, one Control and one ADHD, were identified as outliers and removed from this analysis. Additionally, the test of sphericity was significant (p<0.001) and so Greenhouse-Geiser corrections were applied.

2 One Control subject was removed as an outlier from these analyses for having a large number of COMs more than 3 sd higher than the average.

## Supplementary Material

**Supplementary Table 1.**
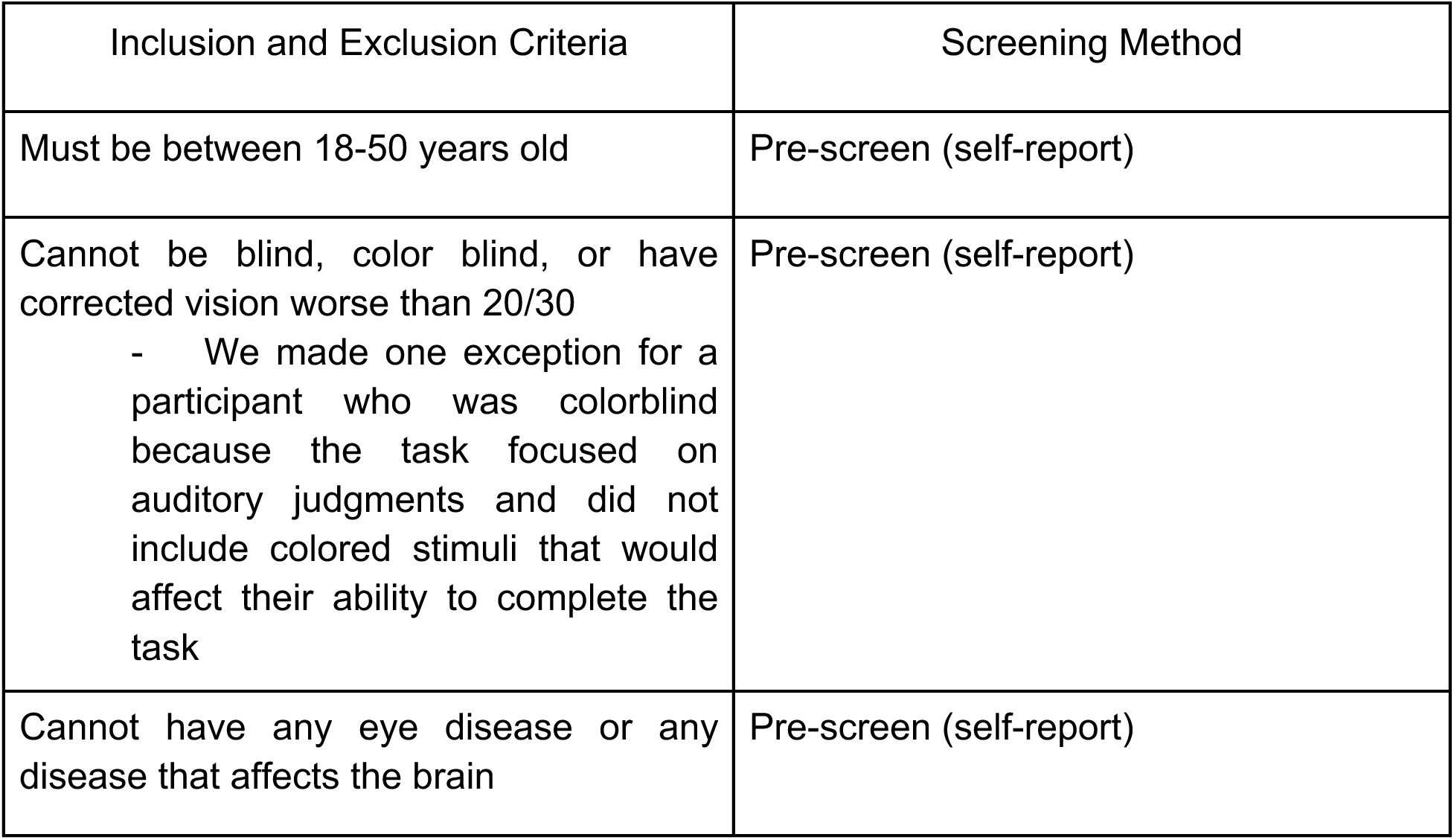
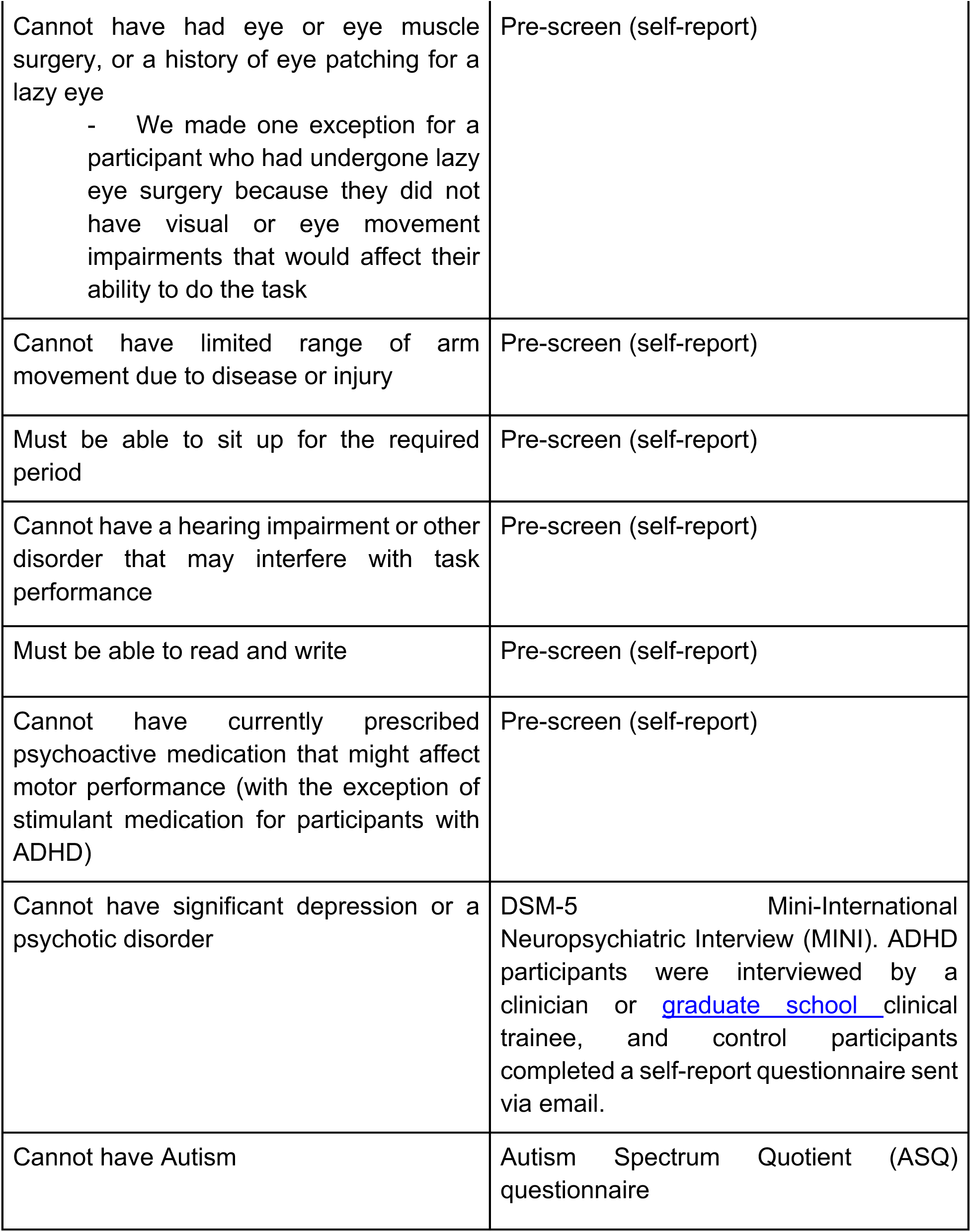
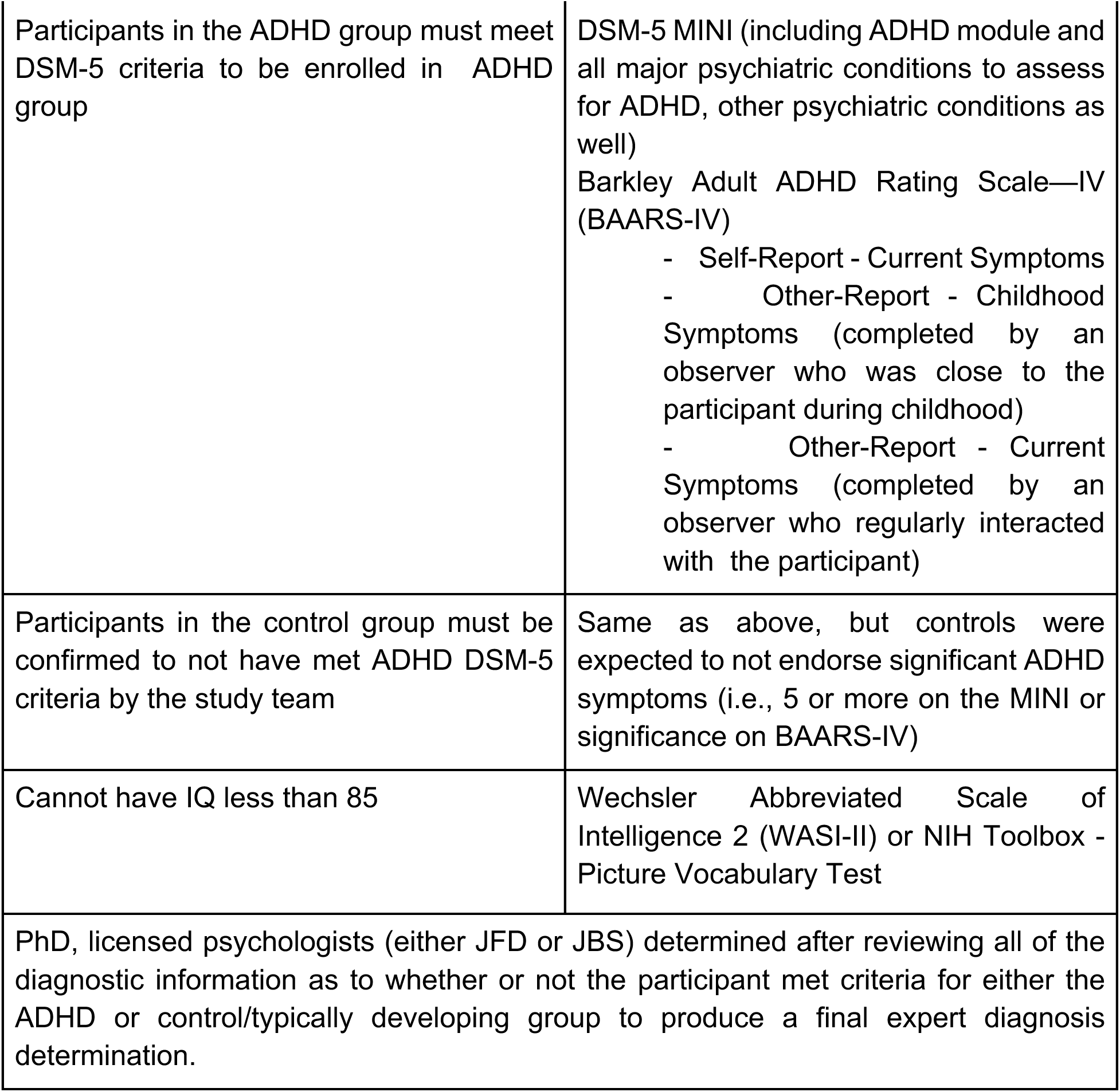
Inclusion and exclusion criteria and methods used to evaluate whether inclusion/exclusion were met.. Criteria are shown in the left column and methods of confirmation are shown in the right column.

**Supplementary Table 2.** BAARS Results.

| **Group** | **Gender** | **Age** | **BAARS_Self_Total** | **BAARS_Inattention** | **BAARS_Hyperactivity** | **BAARS_Impulsivity** | **BAARS_Inatt_SymptomCount** | **BAARS_ImpHyp_SymptomCount** |
|---|---|---|---|---|---|---|---|---|
| ADHD | female | 18 | 63 | 33 | 14 | 16 | 9 | 7 |
| ADHD | female | 23 | 59 | 24 | 19 | 16 | 4 | 9 |
| ADHD | NB | 20 | 55 | 31 | 15 | 9 | 8 | 5 |
| ADHD | NB | 27 | 55 | 27 | 16 | 12 | 7 | 8 |
| ADHD | female | 20 | 53 | 27 | 17 | 9 | 8 | 5 |
| ADHD | male | 28 | 49 | 27 | 14 | 8 | 9 | 4 |
| ADHD | female | 20 | 40 | 19 | 15 | 6 | 2 | 4 |
| ADHD | female | 40 |  |  |  |  |  |  |
| ADHD | male | 38 | 32 | 18 | 9 | 5 | 2 | 1 |
| ADHD | male | 19 | 53 | 25 | 15 | 13 | 5 | 7 |
| ADHD | female | 32 | 49 | 28 | 9 | 12 | 6 | 5 |
| ADHD | female | 21 | 43 | 26 | 8 | 9 | 7 | 3 |
| ADHD | female | 31 |  |  |  |  |  |  |
| ADHD | NB | 19 | 52 | 27 | 11 | 14 | 7 | 6 |
| ADHD | female | 18 | 49 | 27 | 15 | 7 | 7 | 4 |
| ADHD | NB | 31 |  |  |  |  |  |  |
| ADHD | male | 19 | 43 | 19 | 12 | 12 | 2 | 4 |
| ADHD | female | 22 | 45 | 26 | 9 | 10 | 6 | 4 |
| ADHD | female | 19 | 61 | 30 | 16 | 15 | 8 | 8 |
| ADHD | gender nonconforming |  | 55 | 32 | 17 | 6 | 8 | 6 |
| ADHD | male |  |  |  |  |  |  |  |
| Control | female | 19 | 20 | 10 | 6 | 4 | 0 | 0 |
| Control | female | 19 | 22 | 12 | 5 | 5 | 0 | 0 |
| Control | female | 18 | 21 | 11 | 6 | 4 | 0 | 0 |
| Control | female | 22 | 26 | 13 | 6 | 7 | 0 | 1 |
| Control | female | 21 | 18 | 9 | 5 | 4 | 0 | 0 |
| Control | female | 24 | 21 | 12 | 5 | 4 | 0 | 0 |
| Control | female | 21 | 29 | 15 | 10 | 4 | 1 | 2 |
| Control | female | 25 | 21 | 11 | 6 | 4 | 0 | 0 |
| Control | female | 20 | 20 | 10 | 6 | 4 | 0 | 0 |
| Control | female | 22 | 24 | 12 | 7 | 5 | 0 | 0 |
| Control | female | 19 | 19 | 10 | 5 | 4 | 0 | 0 |
| Control | female | 18 | 23 | 11 | 7 | 5 | 0 | 0 |
| Control | male | 22 | 20 | 10 | 6 | 4 | 0 | 0 |
| Control | female | 20 | 20 | 10 | 6 | 4 | 0 | 0 |
| Control | female | 19 | 22 | 12 | 6 | 4 | 0 | 0 |
| Control | female | 19 | 19 | 9 | 6 | 4 | 0 | 0 |
| Control | female | 22 | 19 | 9 | 6 | 4 | 0 | 0 |
| Control | female | 18 | 25 | 13 | 7 | 5 | 0 | 0 |
| Control | female | 18 | 18 | 9 | 5 | 4 | 0 | 0 |
| Control | female | 22 | 20 | 10 | 6 | 4 | 0 | 0 |

**Supplementary Figure 1.**
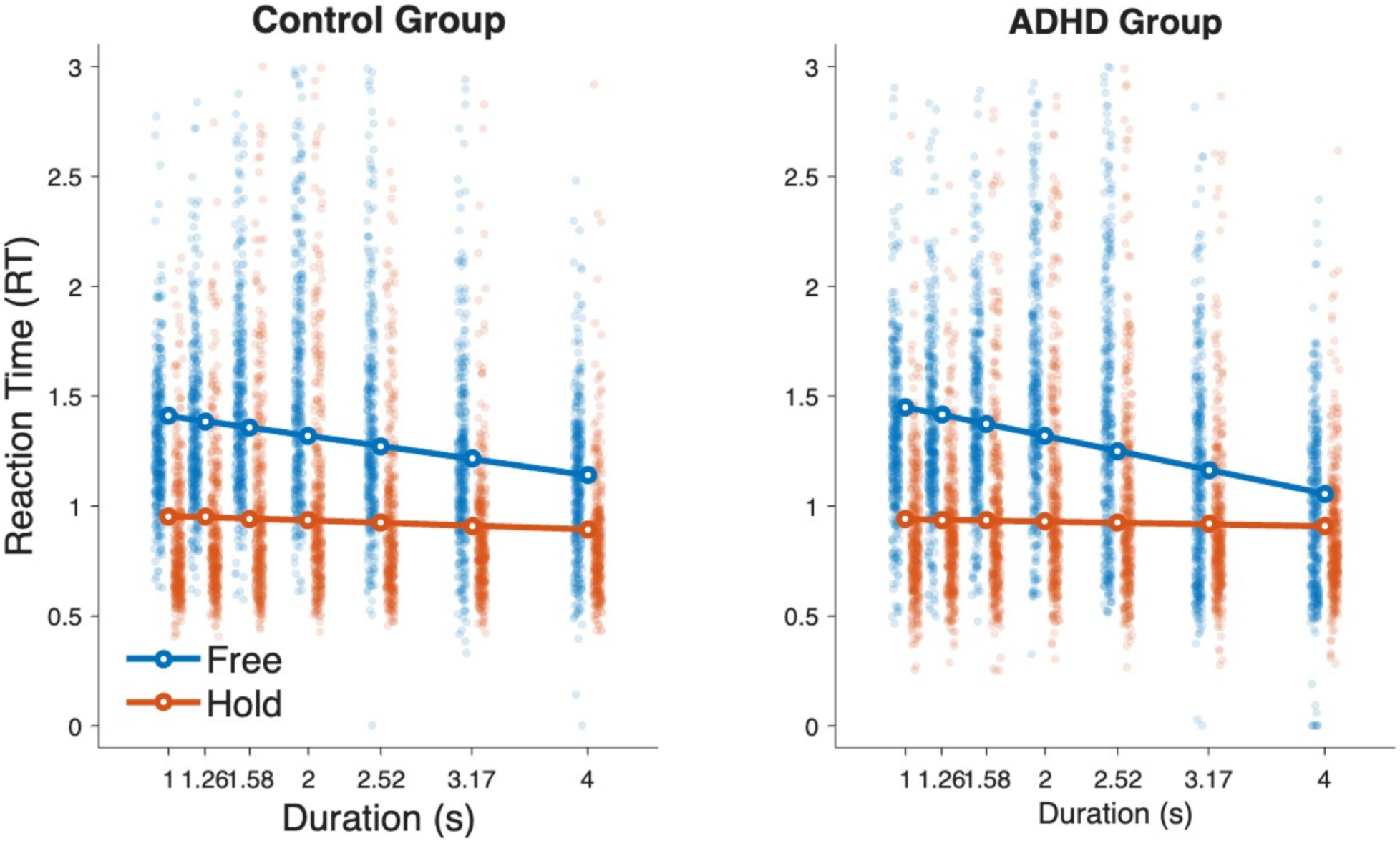
Reaction Time differences between conditions and groups. In both groups, reaction time decreased as a function of duration, yet this increase was steeper on the Free-Movement version of the task than the Hold version. Further, the difference between Free-Movement and Hold slopes was larger in the ADHD group than in Controls. Individual data points represent single-trial reaction times.

**Supplementary Figure 2.**
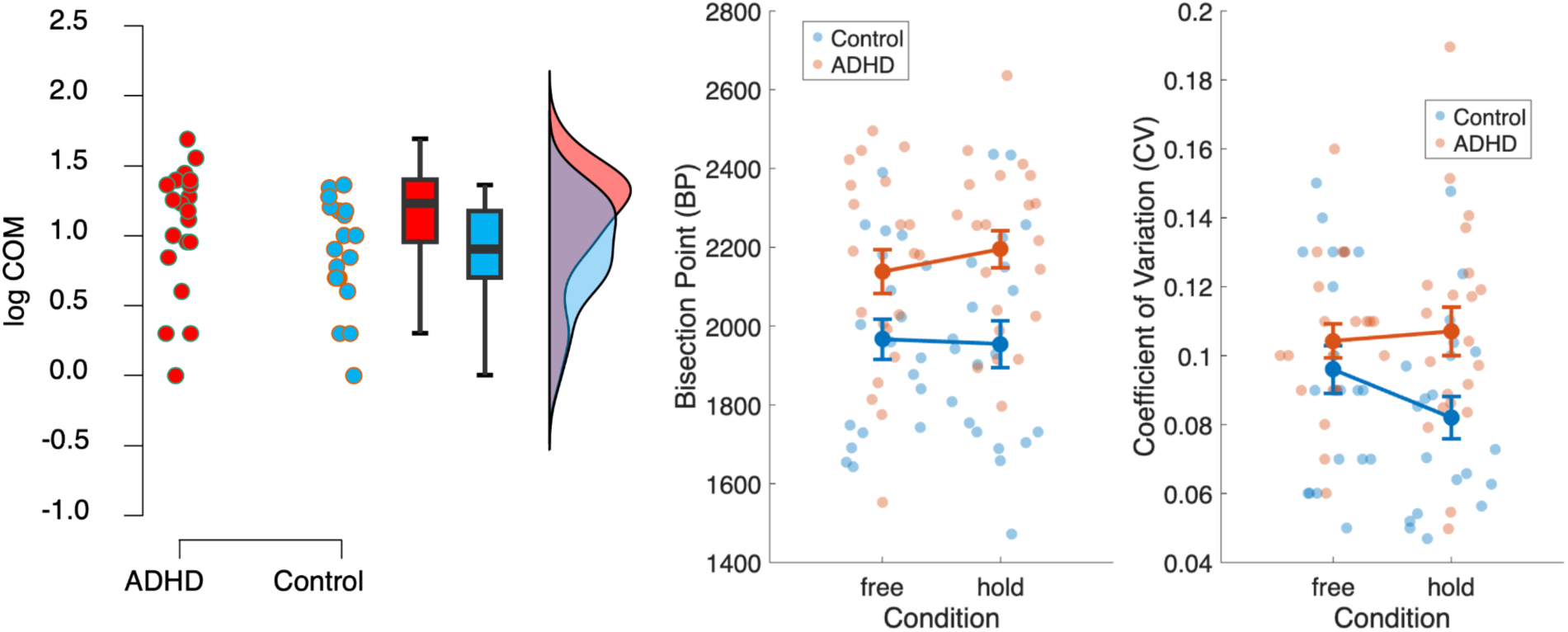
Change of Mind (COM) analyses. Left: differences in the log-transformed number of COMs between groups, with ADHD subjects exhibiting significantly more COMs than Control subjects. Boxplots represent the median and 95% confidence intervals; distributions represent kernel density estimates. Right: re-analysis of the BP and CV comparing Free-movement to Hold trials with COMs removed. The BP effects remained unchanged, with a higher BP across conditions between groups. However, while the CV main effects were unchanged, the differences between conditions were such that removing COMs led to a lowest CV for Control subjects on the Hold condition, and equivalent CVs between Free-movement and Hold conditions for ADHD subjects.

## References

Adler, L. A., Solanto, M., Escobar, R., Lipsius, S., & Upadhyaya, H. (2020). Executive functioning outcomes over 6 months of atomoxetine for adults with ADHD: relationship to maintenance of response and relapse over the subsequent 6 months after treatment. Journal of Attention Disorders, 24(3), 363–372.

Asad, F., Gladhill, K., Peterson, M., & Wiener, M. (2025). Transcranial random noise stimulation shifts time reproduction in opposite directions for ADHD and TD individuals. Neuropsychologia, 211, 109105.

Bader, F., Kochen, W. R., Kraus, M., & Wiener, M. (2019). The dissociation of temporal processing behavior in concussion patients: stable motor and dynamic perceptual timing. Cortex, 119, 215–230.

Balcı, F., & Simen, P. (2014). Decision processes in temporal discrimination. Acta psychologica, 149, 157–168.

Barnard-Brak, L., Roberts, B., & Valenzuela, E. (2020). Examining breaks and resistance in medication adherence among adolescents with ADHD as associated with school outcomes. Journal of Attention Disorders, 24(8), 1148–1155.

Barkley, R. A. (1997). Behavioral inhibition, sustained attention, and executive functions: constructing a unifying theory of ADHD. Psychological bulletin, 121(1), 65.

Castellanos, F. X., Lee, P. P., Sharp, W., Jeffries, N. O., Greenstein, D. K., Clasen, L. S.,… & Rapoport, J. L. (2002). Developmental trajectories of brain volume abnormalities in children and adolescents with attention-deficit/hyperactivity disorder. Jama, 288(14), 1740–1748.

Dahan, A., & Reiner, M. (2017). Evidence for deficient motor planning in ADHD. Scientific reports, 7(1), 9631.

De Kock, R., Gladhill, K. A., Ali, M. N., Joiner, W. M., & Wiener, M. (2021a). How movements shape the perception of time. Trends in Cognitive Sciences, 25(11), 950–963.

De Kock, R., Zhou, W., Joiner, W. M., & Wiener, M. (2021b). Slowing the body slows down time perception. Elife, 10, e63607.

De Kock, R., Zhou, W., Datta, P., Joiner, W. M., & Wiener, M. (2023). The role of consciously timed movements in shaping and improving auditory timing. Proceedings of the Royal Society B: Biological Sciences, 290(1992), 20222060.

Faraone, S. V., Banaschewski, T., Coghill, D., Zheng, Y., Biederman, J., Bellgrove, M. A.,… & Wang, Y. (2021). The world federation of ADHD international consensus statement: 208 evidence-based conclusions about the disorder. Neuroscience & Biobehavioral Reviews, 128, 789–818.

Fassbender, C., Schweitzer, J. B., Cortes, C. R., Tagamets, M. A., Windsor, T. A., Reeves, G. M., & Gullapalli, R. (2011). Working memory in attention deficit/hyperactivity disorder is characterized by a lack of specialization of brain function. PloS one, 6(11), e27240.

Fontes, R. M., Marinho, V., Carvalho, V., Rocha, K., Magalhães, F., Moura, I.,… & Teixeira, S. (2020). Time estimation exposure modifies cognitive aspects and cortical activity of attention deficit hyperactivity disorder adults. International Journal of Neuroscience, 130(10), 999–1014.

Geissler, J., Romanos, M., Hegerl, U., & Hensch, T. (2014). Hyperactivity and sensation seeking as autoregulatory attempts to stabilize brain arousal in ADHD and mania?. ADHD Attention Deficit and Hyperactivity Disorders, 6(3), 159–173.

Gladhill, K., Kock, R. D., Zhou, W., Joiner, W., & Wiener, M. (2024). Mechanically Induced Motor Tremors Disrupt the Perception of Time. eneuro, 11(9), ENEURO-0013.

Gouvea, T. S., Monteiro, T., Soares, S., Atallah, B. V., & Paton, J. J. (2014). Ongoing behavior predicts perceptual report of interval duration. Frontiers in neurorobotics, 8, 10.

Hancock, P. A., & Rausch, R. (2010). The effects of sex, age, and interval duration on the perception of time. Acta psychologica, 133(2), 170–179.

Hart, H., Radua, J., Mataix-Cols, D., & Rubia, K. (2012). Meta-analysis of fMRI studies of timing in attention-deficit hyperactivity disorder (ADHD). Neuroscience & Biobehavioral Reviews, 36(10), 2248–2256.

Hartanto, T. A., Krafft, C. E., Iosif, A. M., & Schweitzer, J. B. (2016). A trial-by-trial analysis reveals more intense physical activity is associated with better cognitive control performance in attention-deficit/hyperactivity disorder. Child Neuropsychology, 22(5), 618–626.

Hosseini, E. A., Nguyen, K. P., & Joiner, W. M. (2017). The decay of motor adaptation to novel movement dynamics reveals an asymmetry in the stability of motion state-dependent learning. PLoS computational biology, 13(5), e1005492.

Hoy, B. A., Bi, M., Lam, M., Krishnasamy, G., Abdalmalak, A., & Fenesi, B. (2024). Hyperactivity in ADHD: Friend or Foe?. Brain Sciences, 14(7), 719.

Kaiser, M. L., Schoemaker, M. M., Albaret, J. M., & Geuze, R. H. (2015). What is the evidence of impaired motor skills and motor control among children with attention deficit hyperactivity disorder (ADHD)? Systematic review of the literature. Research in developmental disabilities, 36, 338–357.

Kopec, C. D., & Brody, C. D. (2010). Human performance on the temporal bisection task. Brain and cognition, 74(3), 262–272.

Lieving, L. M., Lane, S. D., Cherek, D. R., & Tcheremissine, O. V. (2006). Effects of delays on human performance on a temporal discrimination procedure: Evidence of a choose-short effect. Behavioural processes, 71(2-3), 135–143.

London, A. S., Monnat, S. M., & Gutin, I. (2025). Self-Reported ADHD Diagnosis Status Among Working-Age Adults in the United States: Evidence From the 2023 National Wellbeing Survey. Journal of Attention Disorders, 29(6), 399–410.

Machado, A., & Keen, R. (2003). Temporal discrimination in a long operant chamber. Behavioural Processes, 62(1-3), 157–182.

Metcalfe, K. B., McFeaters, C. D., & Voyer, D. (2023). Time-Perception Deficits in Attention-Deficit/Hyperactivity Disorder: A Systematic Review and Meta-Analysis. Developmental Neuropsychology, 1–24.

Mette, C. (2023). Time Perception in Adult ADHD: Findings from a Decade—A Review. International Journal of Environmental Research and Public Health, 20(4), 3098.

Mihali, A., Young, A. G., Adler, L. A., Halassa, M. M., & Ma, W. J. (2018). A low-level perceptual correlate of behavioral and clinical deficits in ADHD. Computational Psychiatry, 2, 141–163.

Mostofsky, S. H., Rimrodt, S. L., Schafer, J. G., Boyce, A., Goldberg, M. C., Pekar, J. J., & Denckla, M. B. (2006). Atypical motor and sensory cortex activation in attention-deficit/hyperactivity disorder: a functional magnetic resonance imaging study of simple sequential finger tapping. Biological psychiatry, 59(1), 48–56.

Mostert, J. C., Onnink, A. M. H., Klein, M., Dammers, J., Harneit, A., Schulten, T.,… & Hoogman, M. (2015). Cognitive heterogeneity in adult attention deficit/hyperactivity disorder: A systematic analysis of neuropsychological measurements. European Neuropsychopharmacology, 25(11), 2062–2074.

Mulder, M. J., Bos, D., Weusten, J. M., van Belle, J., van Dijk, S. C., Simen, P.,… & Durston, S. (2010). Basic impairments in regulating the speed-accuracy tradeoff predict symptoms of attention-deficit/hyperactivity disorder. Biological psychiatry, 68(12), 1114–1119.

Nguyen, K. P., Zhou, W., McKenna, E., Colucci-Chang, K., Bray, L. C. J., Hosseini, E. A.,… & Joiner, W. M. (2019). The 24-h savings of adaptation to novel movement dynamics initially reflects the recall of previous performance. Journal of neurophysiology, 122(3), 933–946.

Norman, L. J., Sudre, G., Price, J., & Shaw, P. (2024). Subcortico-cortical dysconnectivity in ADHD: a voxel-wise mega-analysis across multiple cohorts. American Journal of Psychiatry, 181(6), 553–562.

Nunez, M. D., Vandekerckhove, J., & Srinivasan, R. (2017). How attention influences perceptual decision making: Single-trial EEG correlates of drift-diffusion model parameters. Journal of mathematical psychology, 76, 117–130.

Ratcliff, R. (1978). A theory of memory retrieval. Psychological review, 85(2), 59.

Ratcliff, R. (1993). Methods for dealing with reaction time outliers. Psychological bulletin, 114(3), 510.

Ratcliff, R., & Tuerlinckx, F. (2002). Estimating parameters of the diffusion model: Approaches to dealing with contaminant reaction times and parameter variability. Psychonomic bulletin & review, 9(3), 438–481.

Resulaj, A., Kiani, R., Wolpert, D. M., & Shadlen, M. N. (2009). Changes of mind in decision-making. Nature, 461(7261), 263–266.

Rubia, K., Halari, R., Christakou, A., & Taylor, E. (2009). Impulsiveness as a timing disturbance: neurocognitive abnormalities in attention-deficit hyperactivity disorder during temporal processes and normalization with methylphenidate. Philosophical Transactions of the Royal Society B: Biological Sciences, 364(1525), 1919–1931.

Sarver, D. E., Rapport, M. D., Kofler, M. J., Raiker, J. S., & Friedman, L. M. (2015). Hyperactivity in attention-deficit/hyperactivity disorder (ADHD): Impairing deficit or compensatory behavior?. Journal of abnormal child psychology, 43(7), 1219–1232.

Schmitz, F., & Krämer, R. J. (2023). Task switching: on the relation of cognitive flexibility with cognitive capacity. Journal of Intelligence, 11(4), 68.

Schütt, H. H., Harmeling, S., Macke, J. H., & Wichmann, F. A. (2016). Painfree and accurate Bayesian estimation of psychometric functions for (potentially) overdispersed data. Vision research, 122, 105–123.

Schweitzer, J. B., & Sulzer-Azaroff, B. (1995). Self-control in boys with attention deficit hyperactivity disorder: Effects of added stimulation and time. Journal of Child Psychology and Psychiatry, 36(4), 671–686.

Shapiro, Z., & Huang-Pollock, C. (2019). A diffusion-model analysis of timing deficits among children with ADHD. Neuropsychology, 33(6), 883.

Solanto, M. V., Surman, C. B., & Alvir, J. M. J. (2018). The efficacy of cognitive–behavioral therapy for older adults with ADHD: a randomized controlled trial. ADHD Attention Deficit and Hyperactivity Disorders, 10, 223–235.

Son, H. M., Calub, C. A., Fan, B., Dixon, J. F., Rezaei, S., Borden, J.,… & Liu, X. (2024). A quantitative analysis of fidgeting in ADHD and its relation to performance and sustained attention on a cognitive task. Frontiers in psychiatry, 15, 1394096.

Stone, C., Mattingley, J. B., & Rangelov, D. (2022). On second thoughts: changes of mind in decision-making. Trends in cognitive sciences, 26(5), 419–431.

Taş Dölek, G., Tugba Ozel-Kizil, E., Bastug, G., Baran, Z., & Colak, B. (2021). Impaired auditory and visual time reproduction in adult patients with attention deficit-hyperactivity disorder. Journal of Clinical and Experimental Neuropsychology, 43(2), 176–186.

Voss, A., Rothermund, K., & Voss, J. (2004). Interpreting the parameters of the diffusion model: An empirical validation. Memory & cognition, 32(7), 1206–1220.

Wiecki, T. V., Sofer, I., & Frank, M. J. (2013). HDDM: hierarchical bayesian estimation of the drift-diffusion model in python. Frontiers in neuroinformatics, 7, 14.

Wiener, M., Turkeltaub, P., & Coslett, H. B. (2010). The image of time: a voxel-wise meta-analysis. Neuroimage, 49(2), 1728–1740.

Wiener, M., Parikh, A., Krakow, A., & Coslett, H. B. (2018). An intrinsic role of beta oscillations in memory for time estimation. Scientific reports, 8(1), 7992.

Wiener, M., Zhou, W., Bader, F., & Joiner, W. M. (2019). Movement improves the quality of temporal perception and decision-making. eneuro, 6(4), ENEURO-0042.

Zucker, N. L., Strauss, G. P., Smyth, J. M., Scherf, K. S., Brotman, M. A., Boyd, R. C.,… & Schweitzer, J. B. (2025). Experimental therapeutics: opportunities and challenges stemming from the National Institute of Mental Health workshop on novel target discovery and psychosocial intervention development. Perspectives on Psychological Science, 20(3), 485–502.

